# Mechanistic insights into inducer peptide recognition by the transmembrane histidine kinase of the Sakacin P system

**DOI:** 10.64898/2026.12.21.775546

**Authors:** Wren Scadden, Mahsa Zaker, Shrikrishnan Sankaran

## Abstract

Bacterial two-component systems enable bacteria to detect and respond to environmental signals, often through sensor histidine kinases and their cognate response regulators. One such system, the Sakacin P quorum-sensing pathway (Spp) from *Latilactobacillus sakei*, has been widely adapted for inducible gene expression in *Lactiplantibacillus plantarum* and is increasingly being explored for applications in biosensing, disease detection, and engineered intercellular communication. Central to this pathway is the recognition of the peptide pheromone, SppIP, by the tranmembrane histidine kinase, SppK, which activates downstream gene expression through the response regulator, SppR. Despite its growing relevance in synthetic biology, the molecular basis of SppIP recognition by SppK remains poorly understood, limiting opportunities for rationally engineering their interaction. To address this gap, we combine computational protein modelling with experimental mutagenesis to investigate the SppK–SppIP interaction. AlphaFold 3 and HADDOCK were used to generate different structural models of the complex, followed by *in silico* mutagenesis to identify residues potentially involved in peptide recognition. Selected mutations in SppK and SppIP were subsequently characterized experimentally in *L. plantarum* to assess their effects on signal transduction. The results identified residues critical for SppK activation and revealed that none of the individual computational models adequately explained the experimental observations. Instead, our findings support a proposed structural model combining features of both approaches, in which the N-terminal tail of SppIP inserts into a pocket within SppK, while its helical region contacts extracellular regions of the transmembrane domain. These findings provide new mechanistic insights into peptide recognition by SppK and a foundation for rational engineering of this biotechnologically relevant signaling system.

## Introduction

Bacterial two-component systems (TCSs) are widespread signal-transduction pathways that enable bacteria to detect and respond to environmental stimuli^1–4^. Many comprise a membrane-bound sensor histidine protein kinase (HPK) that detects extracellular signals and undergoes autophosphorylation, followed by phosphate transfer to a cognate response regulator (RR) that controls downstream gene expression^1–4^. One such system from *Latilactobacillus sakei* serves to control the expression of sakacin P, a bacteriocin targeted towards various gram-positive bacteria such as *Listeria monocytogenes*^2,3,5^. In this quorum-sensing pathway, the peptide pheromone (SppIP) accumulates extracellularly with increasing cell density and activates the membrane-bound HPK (SppK) upon reaching a threshold concentration. SppK subsequently phosphorylates the response regulator (SppR), triggering sakacin P expression.

This SppIP-SppK-SppR quorum-sensing pathway has become a versatile signal-transduction module in biotechnology. Beyond its established use in pSIP expression systems for inducible recombinant protein production in *Lactiplantibacillus plantarum*^6,7^, it has recently been incorporated into engineered biosensing architectures. For example, an *L. plantarum*-based lung cancer biosensor was developed in which proteolytic release of SppIP in response to a cancer-associated biomarker, MMP13, triggered reporter expression, enabling non-invasive detection through a urinary readout^8^. Similarly, a recent preprint describes an engineered sourdough consortium employing peptide-mediated communication between yeast and *L. plantarum* to coordinate biosensing and therapeutic responses^9^. Despite this growing interest in exploiting the Spp pathway as a programmable signaling module, the molecular basis by which SppIP is recognized and activates its cognate histidine kinase SppK remains poorly understood. A detailed understanding of these interactions is therefore important both for elucidating the fundamental principles governing peptide-mediated signal transduction and for supporting the continued development of Spp-based biotechnological platforms.

Previous mechanistic investigations of SppK have been limited. Mathiesen *et al.* identified six constitutively active SppK variants through random mutagenesis, with mutations concentrated in the predicted dimerization domain and its linker to the transmembrane (TM) region^10^. This provides useful insight into key residues for signal transduction but does little to elucidate how the peptide is recognized. Studies of related peptide-responsive HPKs, including AgrC, ComD, and PlnB, offer additional mechanistic insights. Structural and sequence analyses indicate that these receptors typically contain six or seven Mutagenesis and domain-exchange studies of AgrC have identified extracellular regions involved in peptide recognition and specificity^13,14^, while further investigations revealed trans-autophosphorylation within receptor dimers and conformational changes associated with activation ^15,16^. More recently, mutational analysis of the competence-stimulating peptide recognized by ComD from *Streptococcus sinensis* demonstrated the importance of its N-terminal residues for receptor activation^17^. However, whether similar recognition and activation mechanisms apply to SppK remains unclear.

Here, we investigate the molecular basis of SppIP recognition by SppK through computational structural modelling and experimental mutagenesis. Different models of the SppK–SppIP complex were generated using AlphaFold 3 and HADDOCK, followed by *in silico* mutagenesis to identify substitutions predicted to differentially affect the proposed interactions. Selected mutations in SppK and SppIP were subsequently characterised experimentally in *L. plantarum* to assess their effects on signal transduction. By integrating these findings, we propose an experimentally informed structural model of the SppK–SppIP interaction that combines features from two of the predicted models, providing new clarity into peptide recognition by this biotechnologically important histidine kinase.

## Results

### In silico modelling and mutagenesis

As no structure of SppK has been experimentally determined, the MEMSAT function of PSIPRED^18^ was first used to predict how SppK might sit within the cell membrane (fig. 1a) before the 3D structure was predicted using AlphaFold3^19^ (fig. 1b). In this model, the transmembrane domain consisted of seven α-helices (TM1 = 6-26, TM2 = 36-53, TM3 = 57-72, TM4 = 83-113, TM5 = 125-147, TM6 = 166-185, TM7 =196-219) connected by loops ranging from the four residues between TM2/TM3 to the 19 residues between TM5/TM6. From TM7, a short linker helix is present that leads into the previously predicted dimerization helix (232-267) where the two monomers are observed to twist together and within which the target histidine (H257) is located. From there, another linker helix connects to the kinase domain (294-448) which has a β-sheet directed away from the rest of SppK and a series of α-helices on the opposite face.

**Figure 1:**
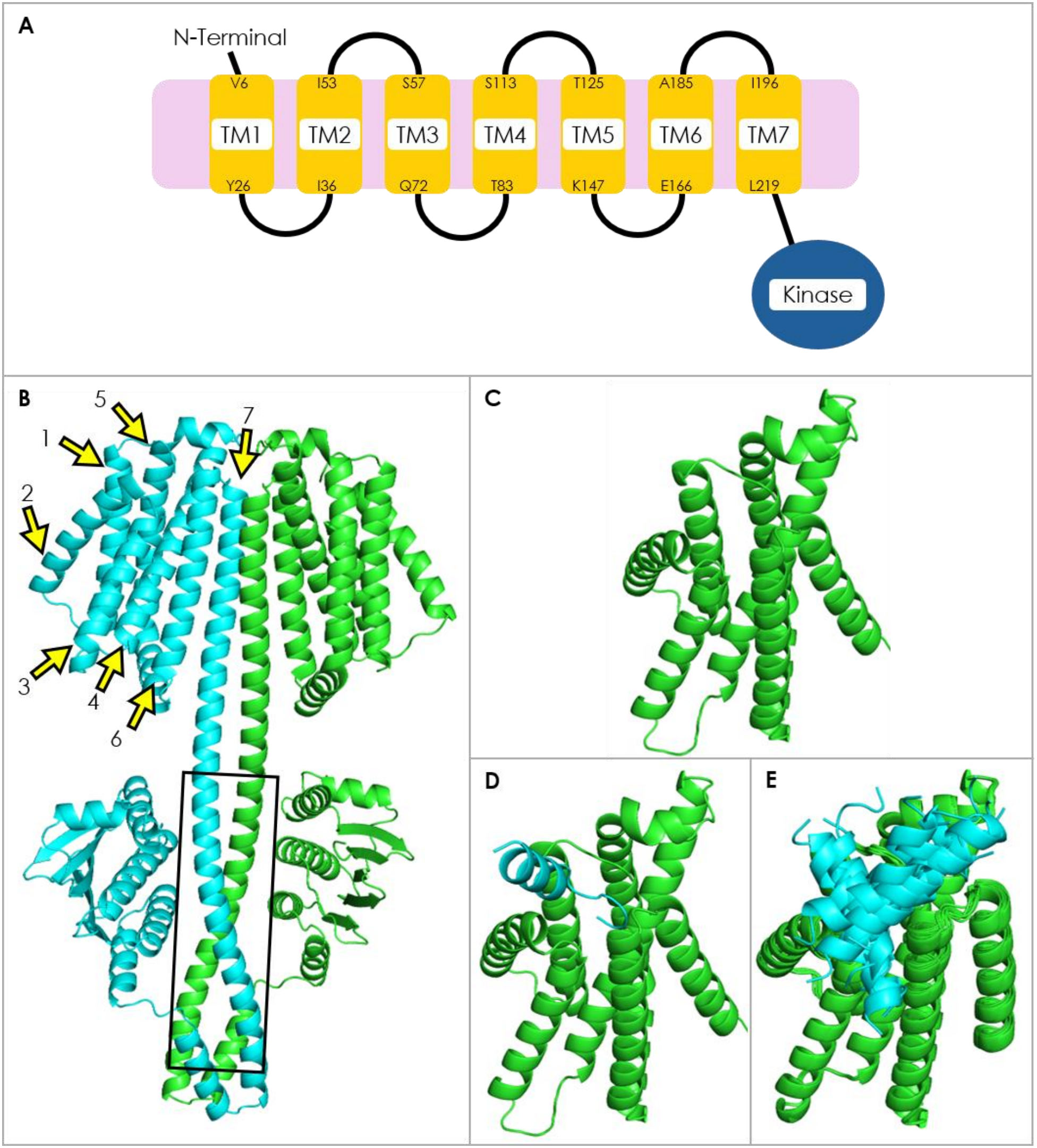
Computational modelling of SppK and SppIP. A: MEMSAT schematic for SppK constructed using the PSIPRED webserver showing transmembrane helices (TM) in yellow and cell membrane shown in pink. B: AlphaFold3 model of an SppK homodimer with transmembrane helices numbered and the proposed dimerization domain shown within a box. C: AlphaFold3 model of a monomeric SppK transmembrane domain. D: AlphaFold3 model of (B) in complex with SppIP. E: 10 overlaid HADDOCK docks of SppIP into (B)

The TM domain of this model (residues 1-213) was separated out and used as the template for predicting how SppIP might interact (fig. 1c). In the AlphaFold3 model, the N-terminal tail of SppIP inserted into a pocket formed by the seven helices of SppK while the helical body was free-floating in solution (fig. 1d). As an alternative, HADDOCK^20^ was employed to predict how the two proteins may fit together in a semi-rigid docking approach (fig. 1e). The top ten ranked clusters of docks (by HADDOCK metrics) contained models that tended to place SppIP flat against SppK without any insertion, either from TM3 to TM4 or TM1 to TM6 (orientated N-C in either direction). This may have been a result of bias introduced when defining “active” residues for HADDOCK, as the entirety of SppIP was defined as active due to a lack of data about which residues are important for the interaction. Regardless, this provided ten alternative interaction states for SppK:SppIP in addition to the AlphaFold3 model, one of which was potentially similar to the native conformation.

To determine which of the 11 available complex models had the highest chance of being correct, an experimental mutagenesis strategy was planned. First, each complex model was subjected to an *in silico* saturation mutagenesis screen using DDMut-PPI^21^ (supplementary information, table S1), with the predicted ΔΔG^affinity^ being calculated for a total of 1026 point mutations in both SppK and SppIP across the eleven models. From this list of mutations, a subset of 19 mutations in SppK (fig. 2a) and 5 mutations in SppIP (fig. 2b) were selected for experimental testing based on their predicted minimal effect on monomeric stability (as calculated by FoldX^22^, supplemental table 1) and their variable effects on each complex model (i.e. predicted to disrupt binding in one model but not another). Additionally, to test the importance of the termini of SppIP, variants were also constructed with a cysteine inserted at either of the termini (fig. 2b).

**Figure 2:**
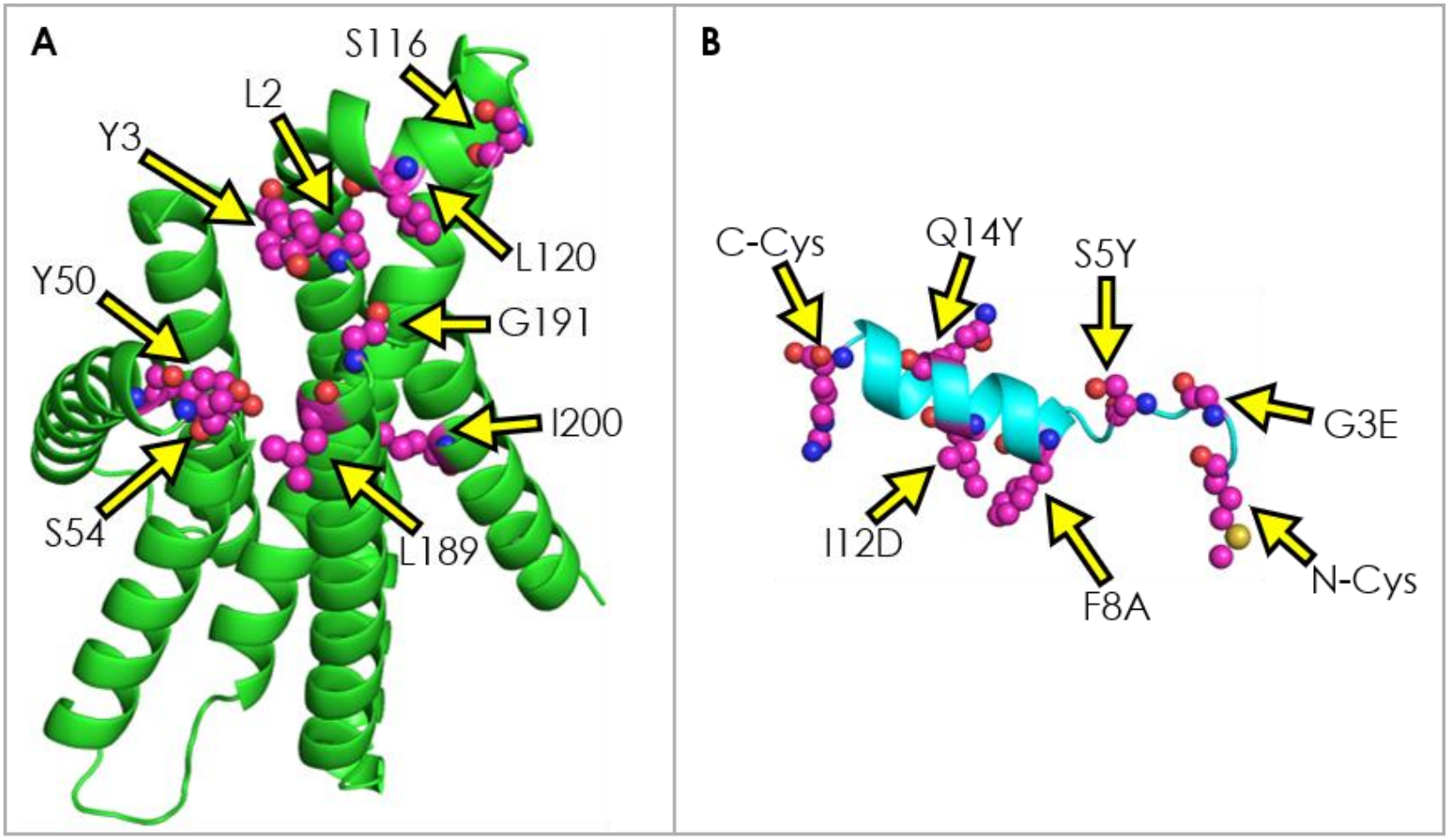
Point mutations selected for experimental testing from DDMut-PPI scan mapped onto 3D structures. A: The 13 SppK mutations experimentally tested, the PCR mutagenesis failed for the remaining six (T4K, D5R, Q117R, N121P, L189D, I196E). B: The seven SppIP variants experimentally tested, termini mutations indicated by showing the terminal residue.

### Experimental mutagenesis and characterisation - SppK

Of the 19 selected SppK mutations, 13 were successfully introduced into the pSIP409 expression system in *L. plantarum*, using mCherry as a fluorescent reporter (Supplementary Figure S1). The variants were initially characterized following induction with 500 ng μL⁻¹ SppIP to identify changes in receptor activity (Figure 3A, Supplementary Table S2). Compared with wild-type (WT) SppK, three mutations (L2P, Y50P, and S54R) completely abolished reporter expression, while Y50D substantially reduced the response. In contrast, I200D exhibited constitutive activity, producing substantial reporter expression even in the absence of SppIP, although further induction remained possible. The remaining variants retained SppIP responsiveness, with several showing significant increases or decreases in reporter expression relative to WT. Flow cytometry confirmed these general trends, with non-functional variants showing fluorescence distributions comparable to uninduced cells and functional variants exhibiting shifts towards higher fluorescence following induction (Figure 3B).

**Figure 3:**
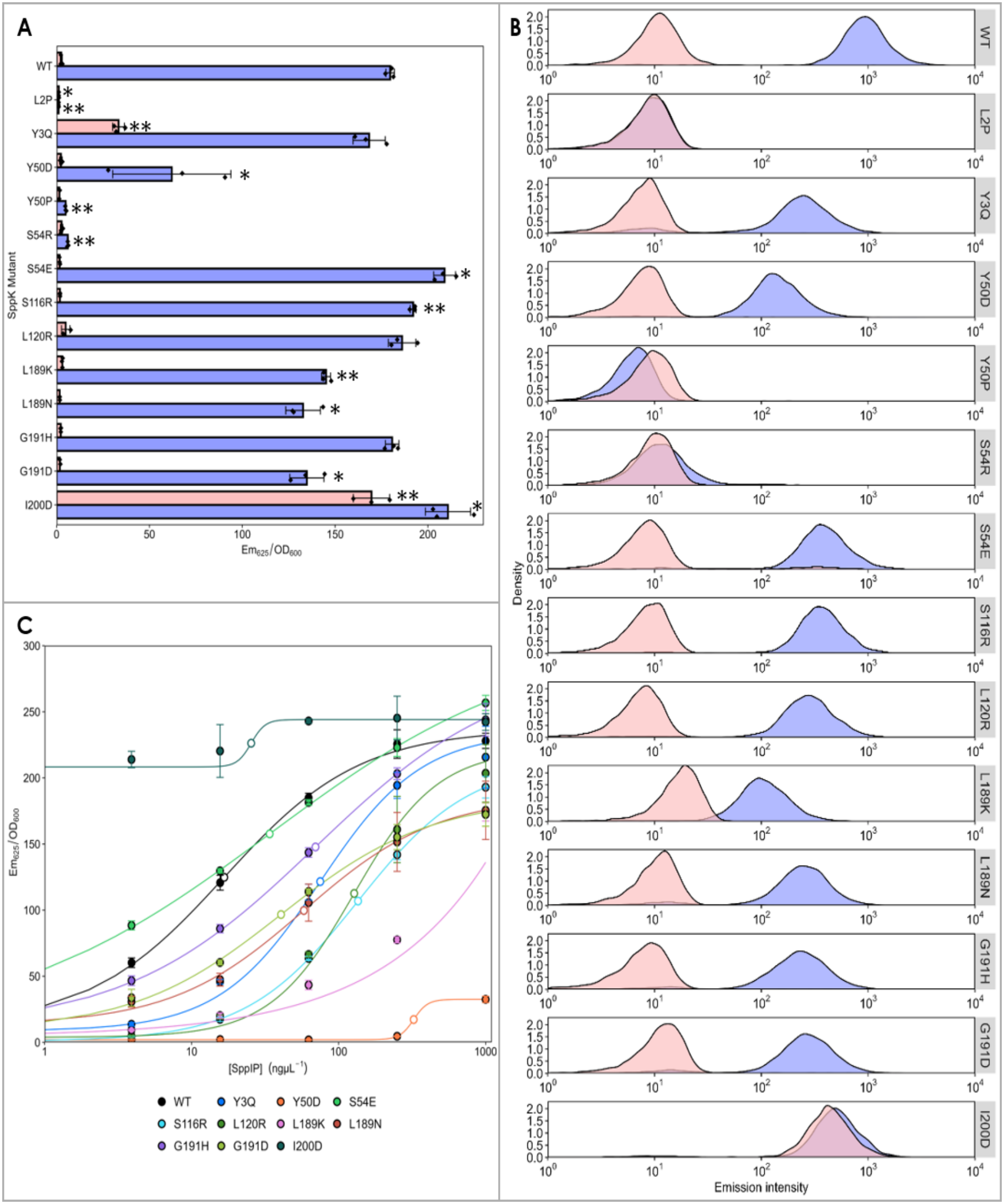
Experimental analyses of designed SppK mutations. A: Induction of mutants with a single SppIP concentration (500 ngμL^−1^) shown in blue, compared to uninduced samples shown in red, with mCherry expression reported as Em625/OD600 ± standard deviation (N = 3, n =3). Statistical significance was calculated relative to WT (induced or uninduced), with * = p < 0.05 and ** = p < 0.005. Detailed results available in supplemental table 2. B: Flow cytometry analysis of inductions shown in (A), with uninduced samples in red, induced samples in blue, emission intensity in the orange channel along the x-axis and probability density shown along the y-axis. C: Dose-response analysis of functional SppK mutants (as identified in A). Recorded data is shown as coloured points, calculated Hill-function fit based on kinetic constants in table 1 shown as a line, and calculated EC50 values shown as white dots (N = 3, n =3).

**Table 1:** Logistic parameters calculated for each SppK mutant dose response*.

| **Mutation** | **Min response**<br>**(Em<sub>625</sub>/OD<sub>600</sub>)** | **Max response**<br>**(Em<sub>625</sub>/OD<sub>600</sub>)** | **Hill Coefficient** | **EC50**<br>**(ngµL<sup>-1</sup>)** |
|---|---|---|---|---|
| **WT** | 12.8 ± 0.9 | 236.8 ± 8.1 | 0.9 ± 0.1 | 16.7 ± 1.4 |
| **L2P** | *No response* |  |  |  |
| **Y3Q** | 8.5 ± 7.4 | 234.6 ± 42.1 | 1.3 ± 0.4 | 75.0 ± 36.3 |
| **Y50D** | 2.0 ± 0.2 | 32.5 ± 2.4 | 9.2 ± 0.4 | 324.0 ± 5.9 |
| **Y50P** | *No response* |  |  |  |
| **S54R** | *No response* |  |  |  |
| **S54E** | 9.1 ± 7.9 | 306.2 ± 17.2 | 0.5 ± 0.1 | 33.9 ± 7.2 |
| **S116R** | 0.7 ± 1 | 212.9 ± 10.6 | 1.1 ± 0 | 135.5 ± 11.4 |
| **L120R** | 3.8 ± 6.6 | 221.4 ± 33.7 | 1.5 ± 0.7 | 127.6 ± 39.3 |
| **L189K** | 4.3 ± 4 | 4.7 x 10<sup>4</sup> ± 1.2 x 10<sup>4</sup> | 0.6 ± 0.1 | 2.7 x 10<sup>7</sup> ± 2.3 x 10<sup>7</sup> |
| **L189N** | 13.1 ± 0.2 | 186.3 ± 17.4 | 1 ± 0.2 | 58.0 ± 5.0 |
| **G191H** | 11.2 ± 4.1 | 284.3 ± 30.8 | 0.7 ± 0.1 | 69.6 ± 18.8 |
| **G191D** | 8.6 ± 7.4 | 184.7 ± 9.4 | 0.9 ± 0.1 | 40.6 ± 10.4 |
| **I200D** | 208.3 ± 1.3 | 244.1 ± 4.9 | 9.1 ± 5.4 | 25.4 ± 24.6 |

*\* Replicate data available in supplemental table 3*

To further characterize the functional variants, dose-response measurements were performed across a range of SppIP concentrations and fitted using a four-parameter logistic model (Figure 3C, Table 1, Supplementary Table S3). WT SppK exhibited an EC50 of approximately 17 ng μL⁻¹, while most mutations increased the EC50 and/or reduced the maximum response. S54E retained a response comparable to WT, whereas S116R, L120R, L189N, G191H, and Y3Q exhibited reduced sensitivity to SppIP. G191D showed a comparatively modest increase in EC50 but a reduced maximum response. The strongest reductions in responsiveness were observed for Y50D and L189K, for which reliable dose-response parameters could not be determined. Interestingly, I200D retained some dose-dependent responsiveness despite its constitutive activity. Several variants also exhibited altered Hill coefficients, although variability between biological replicates limited the interpretation of some fitted parameters.

Finally, time-course measurements were performed over 20 hours following induction with 500 ng μL⁻¹ SppIP to assess the kinetics of reporter expression (Figure 4, Supplementary Table S4). Most functional variants exhibited a gradual increase in fluorescence following induction, although generally at lower rates than WT SppK. Y50D showed particularly weak induction, consistent with its reduced responsiveness in the preceding experiments. I200D was the only variant displaying substantial fluorescence accumulation without SppIP, further confirming its constitutive activity, while retaining an additional response upon induction. Overall, these experiments identified SppK residues that are important for SppIP-dependent activation and revealed mutations that either impair signaling or promote constitutive activity.

**Figure 4:**
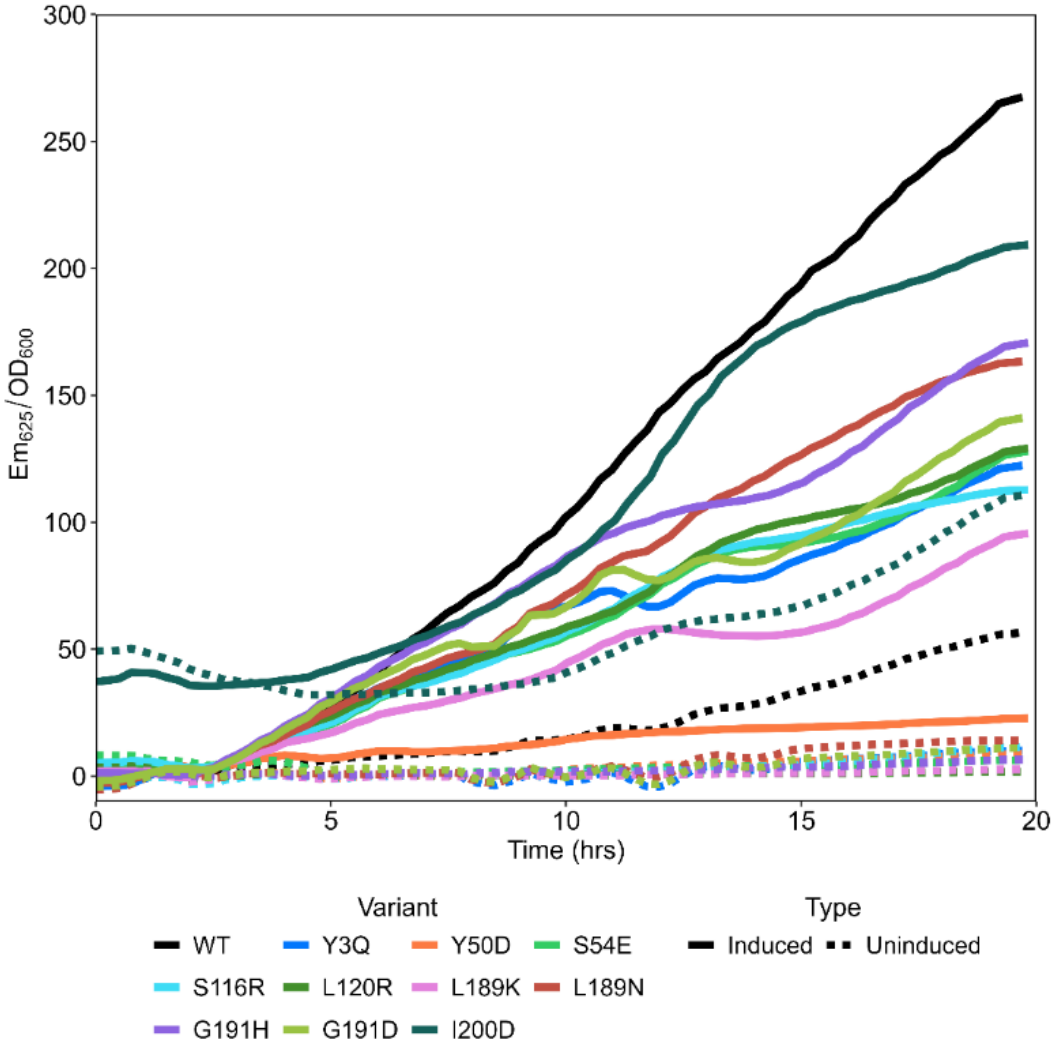
Time course analysis of designed SppK mutations in the presence (solid line) and absence (dashed line) of 500ngμL^−1^ SppIP, with mCherry expression reported as Em_625_/OD_600_ (N = 3, n =3). Individual plots including standard deviation is reported in supplementary information Figure S2.

### Experimental mutagenesis and characterisation -SppIP

Seven SppIP variants were characterized using WT SppK, following the same experimental procedures as for the SppK mutants. Initial measurements at 500 ng μL⁻¹ SppIP revealed that most variants retained activity comparable to WT, while three showed substantial reductions in reporter expression (Figure 5A, Supplementary Table S2). Specifically, G3E and I12D completely abolished SppK activation, whereas the addition of an N-terminal cysteine markedly reduced the response. In contrast, the C-terminal cysteine, S5Y, F8A, and Q14Y variants retained substantial activity. Flow cytometry confirmed these trends, with fluorescence distributions closely matching the corresponding bulk measurements (Figure 5B). Dose-response analysis revealed more pronounced differences between the functional variants (Figure 5C, Table 2, Supplementary Table S3). The C-terminal cysteine variant exhibited an EC50 comparable to WT SppIP, although with a moderately reduced maximum response. F8A showed a modest increase in EC50, whereas S5Y and the N-terminal cysteine variant exhibited substantially reduced sensitivity, with EC50 values increasing more than 10-fold relative to WT. Interestingly, Q14Y showed improved sensitivity, reducing the EC50 from approximately 17 to 7 ng μL⁻¹ while maintaining a similar maximum response. These results demonstrate that substitutions at different positions within SppIP can substantially alter its ability to activate SppK.

**Figure 5:**
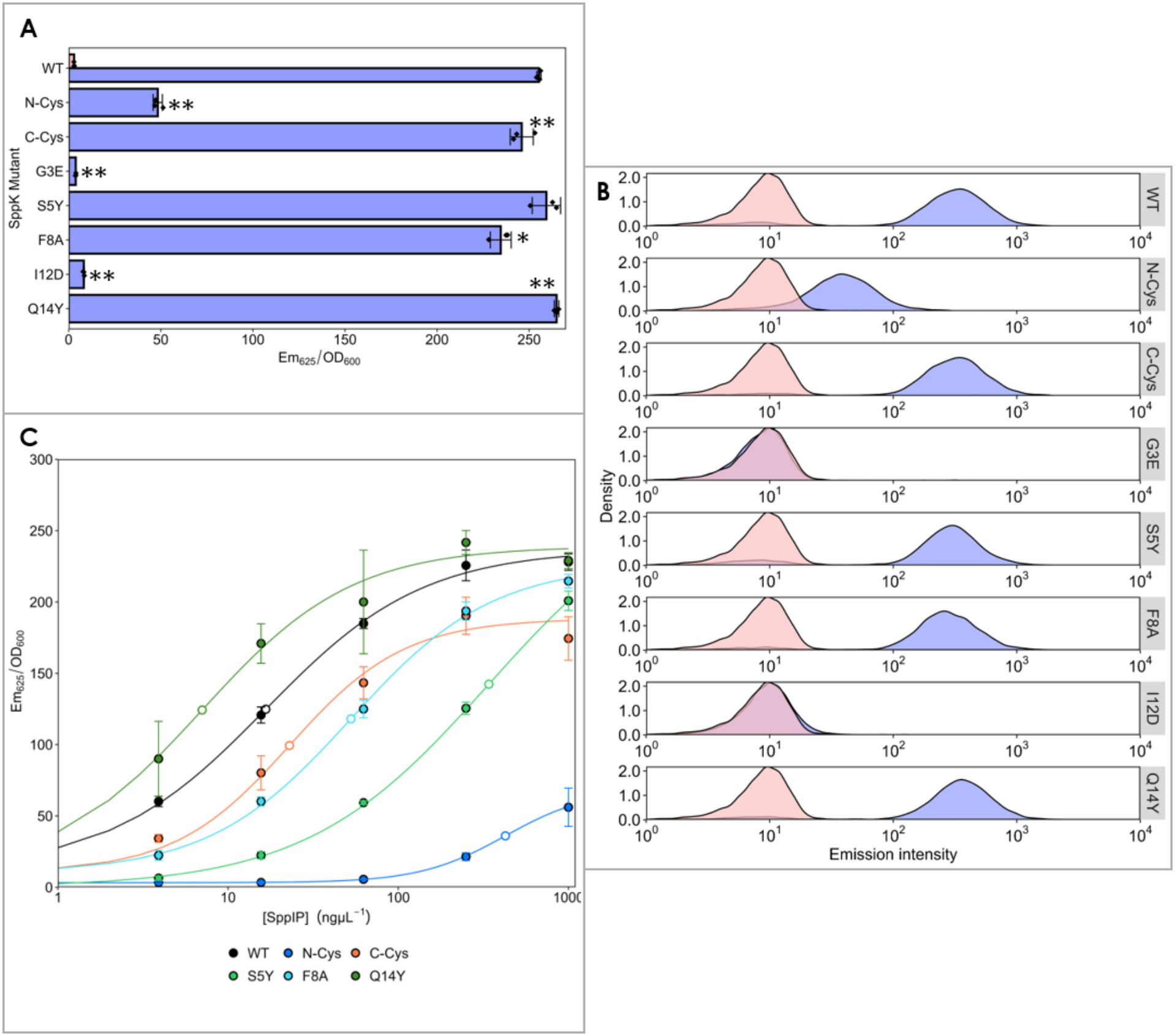
Experimental analyses of designed SppIP mutations. A: Induction of mutants with a single SppIP concentration (500 ngμL^−1^) shown in blue, compared to uninduced samples shown in red, with mCherry expression reported as Em625/OD600 ± standard deviation. Statistical significance was calculated relative to WT (induced or uninduced), with * = p < 0.05 and ** = p < 0.005 (N = 3, n =3). B: Flow cytometry analysis of inductions shown in (A), with uninduced samples in red, induced samples in blue, emission intensity in the orange channel along the x-axis and probability density shown along the y-axis. C: Dose-response analysis of functional SppIP mutants (as identified in A). Recorded data is shown as coloured points, calculated Hill-function fit based on kinetic constants in table 1 shown as a line, and calculated EC50 values shown as white dots (N = 3, n =3).

**Table 2:** Logistic parameters calculated for each SppIP mutant dose response*.

| **Mutation** | **Min response**<br>(Em<sub>625</sub>/OD<sub>600</sub>) | **Max response**<br>(Em<sub>625</sub>/OD<sub>600</sub>) | **Hill Coefficient** | **EC50**<br>(ngµL<sup>-1</sup>) |
|---|---|---|---|---|
| **WT** | 12.8 ± 0.9 | 236.8 ± 8.1 | 0.9 ± 0.1 | 16.7 ± 1.4 |
| **N-Cys** | 3.2 ± 0.5 | 68.9 ± 18.9 | 1.7 ± 0.1 | 426.1 ± 101.0 |
| **C-Cys** | 10.4 ± 4.6 | 188.3 ± 16.2 | 1.3 ± 0.4 | 22.9 ± 2.6 |
| **G3E** | *No response* |  |  |  |
| **S5Y** | 0.0 ± 0.0 | 284.7 ± 29.1 | 0.8 ± 0.1 | 340.9 ± 92.3 |
| **F8A** | 9.8 ± 2.7 | 226.3 ± 5.1 | 1.0 ± 0.1 | 52.8 ± 4.6 |
| **I12D** | *No response* |  |  |  |
| **Q14Y** | 9.4 ± 8.1 | 239.1 ± 7.5 | 1.0 ± 0.4 | 7.0 ± 2.1 |

*\* Replicate data available in supplemental table 3*

Time-course measurements were largely consistent with these observations (Figure 6, Supplementary Table S4). Most functional variants exhibited induction kinetics comparable to WT SppIP, with S5Y showing a nearly identical rate of fluorescence accumulation despite its reduced sensitivity in the dose-response experiments. F8A and Q14Y showed slightly faster induction, while the C-terminal cysteine variant exhibited the highest rate of reporter expression. In contrast, the N-terminal cysteine variant displayed considerably slower induction, consistent with its reduced activity in the preceding experiments. Together, these findings highlight the importance of specific SppIP residues, particularly within its N-terminal region, for effective SppK activation.

**Figure 6:**
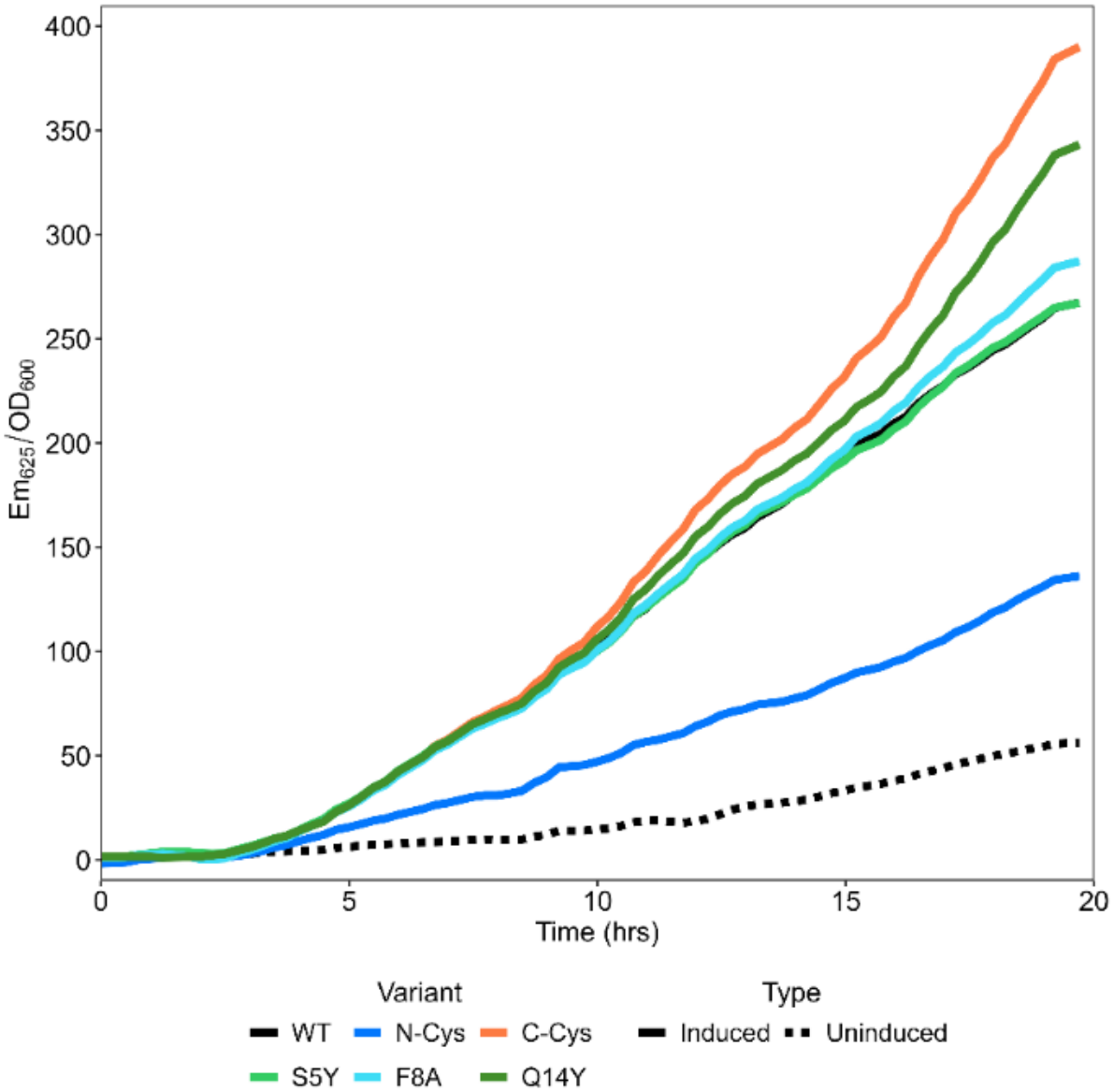
Time course analysis of designed SppIP mutations with of 500ngμL^−1^ SppIP, with mCherry expression reported as Em625/OD600 (N = 3, n =3). Individual plots with standard deviation reported in supplementary information Figure S3

## Discussion

The mutagenesis results provide insights into the SppK-SppIP interaction, revealing distinct effects of substitutions across the proposed binding interface. Together, these findings help evaluate the predicted complex structures and identify regions potentially involved in peptide recognition and receptor activation.

Looking first at SppK, beginning at the N-terminal, the two mutations tested here resulted in very different outcomes. First, L2P completely abolished activation, consistent with DDMut-PPI predictions across all complex models. However, as the leucine side chain points away from SppIP, this effect may arise from proline-induced conformational changes rather than direct disruption of peptide binding. However, a similar disruption is not observed in Y3Q, even though the polarity has been inverted. Rather, an increase in EC50 is observed and a decrease in induction rate. Based on these of results, it is possible that the introduction of a glutamine here is mimicking part of SppIP while occupying part of the normal interface, in essence acting as a ‘competitor’ for SppIP.

The next four SppK mutations tested (Y50D, Y50P, S54R, S54E) are located within the first extracellular loop between TM2/3. Two of these mutants were completely non-functional (Y50P, S54R), one (Y50D) had only a weak response to SppIP, while the fourth (S54E) had no effect on the interaction. It is possible that the effects of the two mutations at Y50 are due to disruptions of the SppK 3D structure, as was predicted by FoldX (supplementary information table S1). Indeed, this residue is buried within the core of SppK and it is not unreasonable to infer that an aspartic acid here would interfere with the hydrophobicity of the core while a proline could interfere with helix formation. However, the weak response of Y50D does suggest SppK has at least folded correctly, but that either SppIP can no longer interact or perhaps the additional charge is interfering with signal transduction. Assuming the effects are indeed due to disruption of the SppK:SppIP interface, we can effectively exclude HADDOCK docks 2, 5, 7, 8, and 13 from consideration as ‘correct’ complexes as this residue doesn’t contribute to the interaction in any of these structures. This possibility is supported by the observed effects at the S54 mutations, with the arginine mutation also completely removing functionality through inverting the direction of polarity while a glutamic acid mutation (with a similar polarity) retains full functionality.

In the second loop between TM4/5, two mutants were tested (S116R and L120R), both of which had little effect on the functionality of SppK but did weaken its response to SppIP by ∼4x (higher EC50 value, slower induction rate). It is likely then that the introduction of arginine residues to this loop does not prevent SppIP from interacting but rather may provide some repulsive force against the mostly positively charged SppIP. As the interaction isn’t completely abrogated, none of the interaction models can be conclusively ruled out, but the DDMut-PPI predictions do suggest that effects from these mutants would most likely be observed in HADDOCK models 5 & 7 (both of which were excluded by disruptive mutations in loop 1).

In the final loop region, between TM6/7, five mutations were tested with varying effects on SppK activity. For most of these mutations (L189N, G191H, G191D), the effect on SppK response was small, with either an increase in EC50, reduction in induction rate, or a reduction in response strength (or all three). This could suggest these residues are less important for SppIP recognition but can still have an effect in a similar vein to the S116R/L120R mutants. A fourth mutation, L189K, led to a larger drop in SppK response, the second largest disruption after Y50D. This may be due to the large increase in charge here repelling SppIP, as may occur in HADDOCK model 8 (which also is the best fit for the first three mutations described for this loop) where the closest contacts include an asparagine, phenylalanine, and isoleucine. It is also possible that the effects are indirect, with the introduction of lysine causing either the helix it is on (TM 6) or the nearby TM3 and associated loop (where Y50 and S54 are located) to undergo conformational shifts that reduce the affinity towards SppIP. The final mutation, I200D, was particularly interesting as the only constitutively active variant identified. Located within TM7, near the proposed signal-transduction pathway connecting the membrane-spanning and cytoplasmic domains, this substitution may favour an active receptor conformation. The introduction of a negatively charged residue into the hydrophobic transmembrane environment could alter local helix packing or electrostatic interactions, potentially mimicking conformational changes normally induced by SppIP binding. However, the precise mechanism underlying this constitutive activity remains to be established.

Moving over to SppIP, the seven mutants tested had widely varying effects on the SppK:SppIP interaction. Beginning with the N-terminus, the two mutations here both had strong effects on the complex, with G3E completely preventing activation while the addition of an N-terminal cysteine caused a large reduction in responsiveness, an increase in EC50, and a drop in induction rate. These all indicate that this tail is critical for function, which best fits with the AlphaFold3 complex structure as this features the tail inserting into SppK. However, it is also possible that the G3E mutation is affecting the interaction simply through the addition of a negative charge, which could also explain the non-functionality of I12D at the opposite termini as these were the only non-functional mutations and the only mutations where a charged residue was introduced. For I12D, this effect could also explain the DDMut-PPI results, where this mutation was predicted to be disruptive in all complex structures except HADDOCK docks 2 and 8.

Of the remaining SppIP mutants, only S5Y strongly weakened the interaction as evidenced by the EC50 increasing over 10-fold. This could be a result of the bulkier tyrosine residue blocking the interface (and thus increasing the energy barrier that must be overcome for a complex to form) or that the removal of the serine prevents a contact from occurring that is important for a fully functional complex but not so important that the interaction is completely disrupted given the induction rate is identical to WT SppIP. Two mutations, meanwhile, had little effect on the complex, with F8A causing a relatively small (but not insignificant) increase in EC50 while the addition of a C-terminal cysteine had no measurable effect on the interaction outside of an increase in induction rate, suggesting these two positions are of only minor importance for the interaction (if of any importance at all). The final mutation, Q14Y, interestingly improved the interaction by lowering the EC50, suggesting that this glutamine was interfering with complex formation in some way.

Based on all this, we can narrow down the predicted interaction models that are most likely correct. Going through the table of DDMut-PPI predictions in order (supplementary information table S1), and with the assumption that all variants were folded correctly and that their impacts were primarily upon complex formation, we can quickly discard HADDOCK docks 2, 5, 6, 7, 8, and 13 because of the non-functionality observed for SppK Y50P and SppIP G3E/I12D. The non-functionality observed for S54R and reduced functionality of Y50D favour HADDOCK dock 12 as this was the complex structure where DDMut-PPI predicted the greatest effects, but it does not exclude the others as it is unclear how much of an effect would be needed to disrupt the interaction. It is, however, unlikely to be dock 14 as S54E (no effect) was predicted to have a greater effect on the interaction than S54R, meaning it would be disruptive in this model (which was not observed). It is also less likely to be docks 1 or 4 as these were predicted to be strongly affected by the S116R mutation to the point of non-functionality (based on the large magnitude of the predicted ΔΔG^affinity^) rather than the increase in EC50 that was observed. Dock 12 being correct also fits with the effects observed for L189K/N which were predicted to affect all models except the AlphaFold3.

However, this complex structure does not fit the SppIP mutants as perfectly. Indeed, the N-terminal cysteine and G3E non-functionality fit better with the AlphaFold3 complex structure while the reduction in activity for S5Y better fits HADDOCK dock 6 as the only structure with a large reduction in affinity predicted, even if this model doesn’t fit with the disruption observed for G3E. The improved EC50 observed for Q14Y does fit with the predicted increase in affinity for dock 12, although it isn’t a large predicted increase and fits better with dock 7 (although it too has been previously excluded) and does also allow us to exclude HADDOCK dock 1 as it is predicted to disrupt this complex.

Taken together, the mutagenesis results indicate that no individual computational model adequately explains the observed effects of SppK and SppIP substitutions. Instead, different aspects of the experimental data support features of distinct models. The strong effects of SppIP N-terminal modifications are consistent with the pocket-insertion configuration predicted by AlphaFold 3, whereas the effects of substitutions in the SppK extracellular loops and other SppIP positions are more consistent with HADDOCK dock 12. We therefore propose a combined model in which the SppIP N-terminal tail inserts into the SppK pocket, while its helical region extends across the extracellular surface to contact the first extracellular loop (Figure 7).

**Figure 7:**
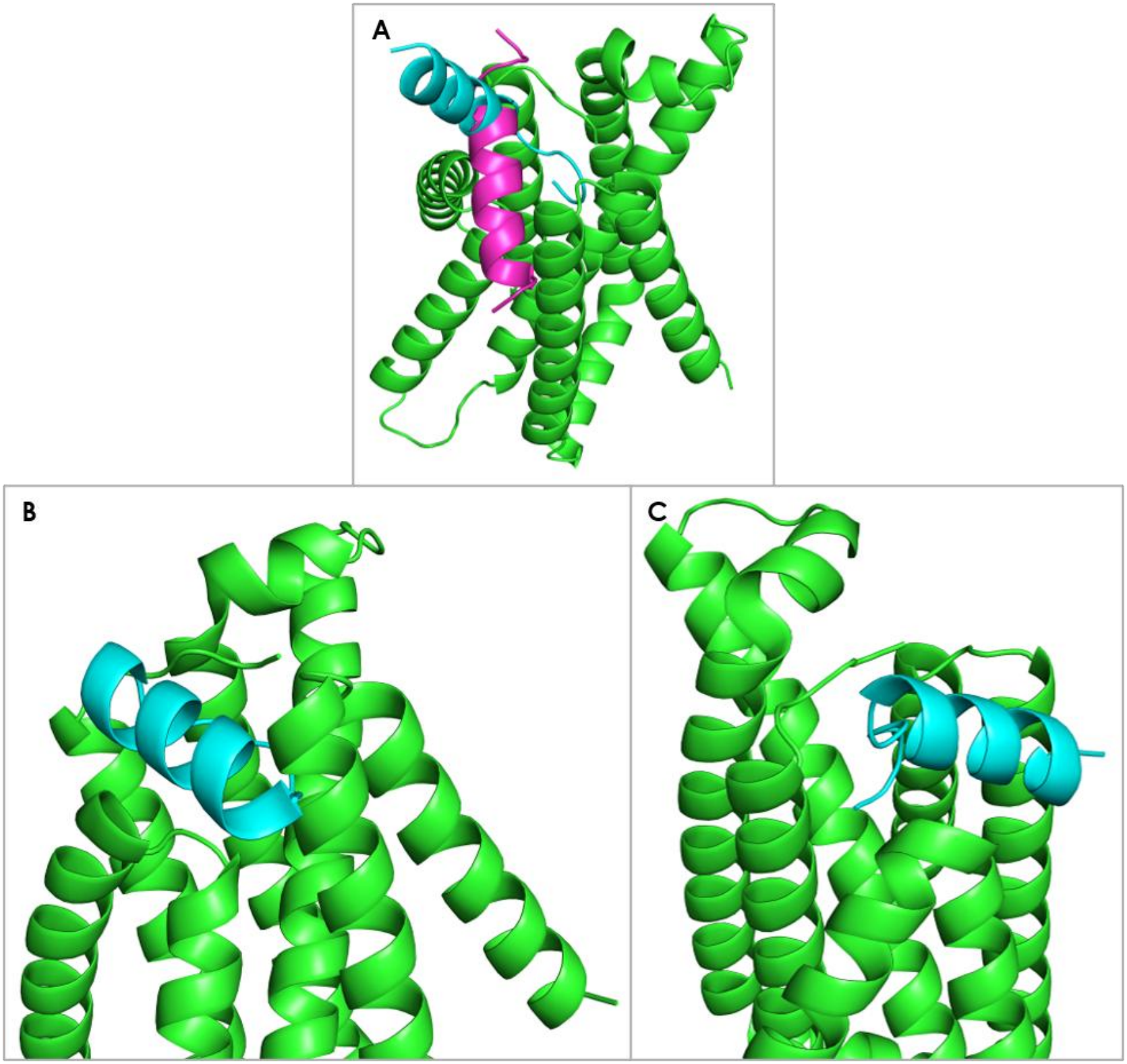
Proposed model of SppK:SppIP interaction. A: Overlay of AlphaFold3 model and HADDOCK dock 12 model, with SppK in green (from AlphaFold3 model), AlphaFold3 SppIP in cyan and HADDOCK 12 SppIP in magenta. B & C: Constructed model combining SppIP position of AlphaFold3 and HADDOCK dock 12, (C) rotated 90° relative to (B)

This model is still hypothetical, however, and further investigation is required to refine it to better fit the biological reality. *In vitro,* this could include screening additional SppK/SppIP variants, potentially multiple simultaneous mutations in either protein or attempting to recover functionality of a non-functional SppK mutant by mutating SppIP (or vice versa).

Overall, the results presented herein provide the best structural model to date of the SppK-SppIP interaction, an important advance towards understanding the overall signal transduction mechanism which in turn can help with the development of improved SppK/SppIP based biotechnological platforms.

## Materials & methods

### Chemical reagents

Unless otherwise stated, all buffers/media used were prepared in Type 1 ultrapure water (MQ) produced by an Elix Essential Water Treatment System (Merck-Millipore, Germany) and chemicals stocks were obtained from Carl Roth (Germany) or Merck-Millipore (Germany)

### Plasmids & cell lines

SppK was expressed using a modified version of the pSIP 409 plasmid,^7^ with mCherry as the reporter for expression. *Escherichia coli* DH5α from New England Biolabs was used following transformation as a storage cell line before being transformed into *Latiplantibacillus plantarum* WCFS1.

### Computational methods

#### AlphaFold3

3D models of the monomeric SppK transmembrane domain (residues 1-213, SppK_TM_), SppIP, SppK_TM_:SppIP complex, and dimeric full length SppK were generated using the AlphaFold3 webserver (https://alphafoldserver.com/)^19^. Generated structures were inspected using PyMOL software to check for any large structural errors.

#### HADDOCK

The HADDOCK 2.4 webserver (https://wenmr.science.uu.nl/haddock2.4/)^20^ was used to generate alternative conformations of the SppK_TM_:SppIP complex. Settings were kept to default, except for definitions of active residues. For SppIP, all 19 residues were defined as active while for SppK, active residues were extracellular loops as identified by a MEMSAT-SVM analysis on the PSIPRED webserver (https://bioinf.cs.ucl.ac.uk/psipred/)^18^, with a three-residue buffer either side of the loop (i.e. the MEMSAT-SVM loops were 1-5, 54-56, 114-124, 186-195 and the active residues were 1-8, 51-59, 111-127, 183-198). From each output cluster of structures, the top ranked model (by in-built scoring) from each was selected for subsequent analyses.

#### DDMut-PPI

Identification of mutations that may disrupt the SppK:SppIP complex was done by saturation mutagenesis within the interface analysis function of the DDMut-PPI webserver (https://biosig.lab.uq.edu.au/ddmut_ppi/)^21^. Output CSV files were concatenated separately for SppK and SppIP for analysis.

#### FoldX mutagenesis

The BuildModel command of FoldX^22^ was used to calculate the effect of mutations made by DDMut-PPI on monomeric SppK and SppIP. All mutations made in any of the DDMut-PPI simulations were used as inputs for a Python script that generated full length mutant SppK/SppIP sequences from them. These mutant files, along with an appropriate PDB file (SppK_TM_ or SppIP) served as the inputs for the BuildModel command, with all settings remaining as default. The energy data within the difference.fxout files (ΔΔG between mutant and WT models) was added to the DDMut-PPI as another factor to be considered when selecting mutants for experimental analysis, so as to avoid mutations that are likely to disrupt the protein structure.

#### Mutagenesis primer design

Primers for mutagenesis of SppK were designed within the SnapGene software to be between 15-30 bp, have a net Tm of 55-63°C (evaluated using the NEB Tm calculator, https://tmcalculator.neb.com/), and without internal hairpins, homodimerization, or heterodimerization (evaluated using the IDT oligoanalyzer tool, https://eu.idtdna.com/pages/tools/oligoanalyzer). Designed primers were ordered from Eurofins Genomics (Germany) with no modifications and resuspended in DNase free water to a concentration of 100 pmolμL^−1^.

### Experimental methods

#### Q5 Mutagenesis

Polymerase chain reactions (PCRs) were conducted in a Biometra TAdvanced PCR machine (Analytik-Jena, Germany) using 26 μL MQ, 2 μL each of forward/reverse primers at 10 pmolμL^−1^, 1 μL template plasmid, 8 μL 5x Q5 polymerase reaction buffer (New England Biolabs, Germany), 0.8 μL DNTPs at 10 mM each, 0.4 μL Q5 polymerase at 2000 UmL^−1^. The reaction itself consisted of 2 minutes at 95°C, 28 cycles of 20s at 95°C – 35s at the primer Tm – 3.25 minutes at 72°C, before a final 10 minutes at 72°C. Once completed, amplified DNA was analysed using DNA gel electrophoresis, which was conducted using 1.0% agarose gels with 1.5 μL SYBR safe (New England Biolabs, Germany) per 60 mL agarose solution. Samples to be analyses were combined in a 1:5 ratio with 6X Purple Loading Dye (New England Biolabs, Germany) and run alongside a 1kb plus DNA Ladder (New England Biolabs, Germany) at 100V for 30min in a chamber containing TAE Buffer. Results were visualised using a ChemiDoc MP imaging system (Bio-Rad, Germany). Successfully amplified DNA molecules were circularised using a KLD reaction following the manufacturers protocol (New England Biolabs, Germany).

#### Heat shock transformation into Escherichia coli DH5α

Isolation of successful mutants was carried out within *E. coli DH5α*, following a modified form of the transformation protocol from New England Biolabs. In the modified protocol the volume of competent cells was reduced to 20 μL, prior to plating cells were spun down at 4000 rpm (4740 x g) in a Rotanta 460 RS centrifuge (Hettich, Germany) and 500 μL of the supernatant was removed, with the cells being resuspended in the remaining volume and 100 μL of this being plated onto LB plates with 200 μgmL^−1^ erythromycin. Individual colonies were selected and grown overnight at 37°C in 5 mL LB with 200 μgmL^−1^ erythromycin, from which plasmids were extracted using the PureLink Quick Plasmid Miniprep Kit (ThermoFisher, Germany) to be sent for sequencing by Eurofins Genomics.

#### Electroporation into Lactiplantibacilus plantarum WCFS1

Plasmids with the correct SppK sequence were transformed into electrocompetent L. plantarum WCF01. To generate the competent cells, 1 mL of *L. plantarum* overnight culture in MRS media was combined with 20 mL of fresh MRS media and 5 mL 1% (w/v) glycine, before being left to grow at 37°C until an OD600 of 0.8 was reached as measured by a NanoDrop™ One UV-Vis Spectrophotometer (ThermoFisher Scientific, USA). Cultured cells were harvested by centrifugation at 4000 rpm (4740 x g) for 12min at 4°C in a Rotanta 460 RS centrifuge (Hettich, Germany), after which the supernatant was discarded. The cell pellets were next washed twice with 5 mL ice-cold 10 mM MgCl2, then 5 mL of an ice-cold solution of 0.5 M sucrose + 5% (v/v) glycerol, and finally 1 mL of the same sucrose/glycerol solution. For each wash, the cells were resuspended and centrifuged at 3363 x g for 10min, with the supernatant discarded each time. After the final wash, cells were resuspended in 450 μL of the sucrose/glycerol solution and split into 40 μL aliquots. For the transformation by electroporation, 1000 ng of plasmid DNA was added to one of these aliquots and incubated on ice for 10 min, alongside a MicroPulser Electroporation Cuvettes (Bio-Rad, Germany). After the incubation, the cell/plasmid mixture was transferred to the cuvette and inserted into a MicroPulser Electroporator (Bio-Rad, Germany) to receive a single 5 ms pulse at 1.8 kV. 1 mL of MRS media was added to the cuvette immediately following the pulse, with the whole volume being transferred to a 1.5 mL microcentrifuge tube to be incubated at 37°C with 250 rpm shaking for 3hrs. Once grown, cells were pelleted at 4000 rpm in a Rotanta 460 RS centrifuge (Hettich, Germany) for 5min, with 800 μL of the supernatant being removed afterwards. The cells were resuspended in the remaining volume, plated on MRS agar containing 10 μgmL^−1^ Erythromycin, and grown at 30°C for two days.

#### Induction of mCherry expression with SppIP

Induction of mCherry expression in transformed *L. plantarum* began by subculturing an overnight culture to an OD600 of 0.1 in MRS medium supplemented with 10 μgmL^−1^ erythromycin. This was allowed to grow to an OD600 of 0.3 at 37°C, at which point SppIP was added from a stock of 520 ngmL^−1^ to a final concentration of 3.9-1000 ngμL^−1^ depending on the application (500 ngμL^−1^ was used for single-concentration trials & kinetics, 3.9/15.6/62.5/250/1000 nguL^−1^ were used for dose-response trials). The induced cultures were left to express mCherry overnight (∼16hrs) before measurement for single dose & dose-response trials, while for kinetic analyses samples were transferred to a measurement plate and emission/OD600 data were quantified every 20minutes 50 times. mCherry fluorescence (exc = 587nm, emi = 625 nm) was quantified in two ways, using a Infinite® M Plex multimode microplate reader (TECAN, Switzerland) to measure the total fluorescence (normalised by OD600) and with a Guava EasyCyte flow cytometer (Cytek Bioscience, Netherlands) to measure the distribution of fluorescence within a population (only for single-concentration trials).

### Use of LLM in manuscript preparation

An official institutional account of Microsoft Copilot (powered by GPT-6 reasoning model) was used to assist with language editing and shortening the manuscript without altering its scientific content.

## Supporting information

PDB files

## Acknowledgements

We thank Varun Sai Tadimarri for his contributions to cloning the improved WT pSIP409+ strain. This work was supported by a Deutsche Forschungsgemeinschaft (DFG) Special Priority Program (SPP2451 – Engineered Living Materials with Adaptive Functions) Research Grant (Project # 541297755), and the Leibniz Association through the Leibniz Science Campus on Living Therapeutic Materials (LifeMat).

## Data availability

The information provided in the main text and supporting information are sufficient to reproduce the experiments described in this study. The raw and processed datasets along with relevant metadata are available from the corresponding author upon reasonable request.

## Supplementary Information

A supplementary information file is provided including DDMut-PPI and FoldX predictions, validation of the modified pSIP expression system, and detailed single-dose, dose-response, and time-course data for SppK and SppIP variants. Structural files of the Alphafold3 and Haddock predictions along with our experimentally-inferred model are also provided.

