## Supplementary information for "Mechanistic insights into inducer peptide recognition by the transmembrane histidine kinase of the Sakacin P system"

***Corresponding author details:**

Email - shrikrishnan.sankaran@leibniz-inm.de

Phone - +49 (0)681-9300-167

Table S1: DDMut-PPI* and FoldX** results for experimentally tested*** SppK/SppIP**** mutations in AlphaFold3 and HADDOCK***** complex models

| Mutation | AlphaFold | H_ 1 | H_ 2 | H_ 4 | H_ 5 | H_ 6 | H_ 7 | H_ 8 | H_ 12 | H_ 13 | H_ 14 | Monomer |
|---|---|---|---|---|---|---|---|---|---|---|---|---|
| **L2P** | -2.77 | -3.43 | -3.21 | -2.23 | -2.97 | -3.30 | -2.77 | -2.53 | -2.11 | -2.36 | -2.34 | 1.40 |
| **Y3Q** | -1.45 | -1.76 | -0.75 | -1.20 | -2.26 | -2.19 | -1.41 | -2.54 | -1.41 | -1.81 | -1.60 | -0.25 |
| **Y50D** | -1.97 | -2.06 | | -0.59 | | -2.78 | | | -2.76 | | -2.88 | 4.68 |
| **Y50P** | -2.59 | -3.26 | | -2.23 | | -3.78 | | | -3.67 | | -3.83 | 6.30 |
| **S54R** | -0.50 | -1.38 | -0.16 | -0.43 | -0.44 | -0.17 | -0.71 | -1.00 | -3.25 | -1.07 | -1.42 | 0.93 |
| **S54E** | -0.30 | 0.80 | -0.28 | -0.15 | 0.42 | -0.47 | 0.06 | -0.23 | -1.00 | -0.91 | -2.38 | 2.52 |
| **S116R** | | -3.25 | -3.97 | -4.32 | -2.00 | | -2.29 | | | | | 1.25 |
| **L120R** | | | | | -3.09 | | -2.13 | | | | | 1.03 |
| **L189K** | | -2.06 | -2.07 | -2.70 | -2.63 | -2.41 | -2.43 | -2.18 | -2.73 | -2.50 | -2.14 | -0.30 |
| **L189N** | | -1.53 | -1.70 | -2.57 | -2.65 | -2.10 | -1.66 | -1.65 | -2.18 | -2.41 | -0.37 | 0.10 |
| **G191H** | | -0.89 | -4.54 | -4.39 | -2.04 | -0.71 | -5.57 | -0.90 | | | -0.88 | 1.67 |
| **G191D** | | -0.84 | -3.72 | -2.32 | -2.42 | -0.51 | -4.95 | 0.31 | | | -1.17 | 1.93 |
| **I200D** | -2.38 | | | | | | | | | | | 2.40 |
| ***T4K*** | *-2.68* | *-1.58* | | | *-0.79* | *-1.53* | *-0.99* | *-0.95* | *-1.16* | *-1.24* | *-1.34* | *-0.19* |
| ***D5R*** | *-1.28* | *-1.46* | | | | *-1.90* | | | *-2.01* | *-1.57* | *-2.85* | *4.01* |
| ***Q117R*** | | *-1.73* | *-2.72* | *-1.24* | *-1.10* | | *-1.30* | *-1.31* | | | | *0.63* |
| ***N121P*** | | *-3.31* | *-1.71* | *-3.00* | *-2.90* | *-2.53* | *-2.22* | *-2.13* | | | | *1.74* |
| ***L189D*** | | *-2.30* | *-2.52* | *-2.67* | *-3.55* | *-2.36* | *-2.51* | *-2.40* | *-2.51* | *-3.15* | *-1.63* | *1.13* |
| ***I196E*** | *-2.22* | | *-0.54* | | | | | | | | | *0.15* |
| **N-Cys** | *Not tested* | | | | | | | | | | | |
| **C-Cys** | *Not tested* | | | | | | | | | | | |
| **G3E** | -5.26 | -0.76 | -1.32 | -0.54 | -0.61 | | -3.03 | -2.77 | -0.46 | -0.78 | -0.40 | -0.17 |
| **S5Y** | -0.05 | 0.52 | 0.18 | 0.36 | 0.53 | -3.48 | 0.26 | 0.52 | 0.75 | -0.62 | 0.87 | -0.16 |
| **F8A** | -0.89 | | | -0.75 | -0.76 | -2.38 | | -0.54 | -0.64 | -0.80 | -2.17 | 1.04 |
| **I12D** | -3.48 | -3.82 | | -2.98 | -3.91 | -4.65 | -3.12 | | -4.57 | -3.56 | -4.40 | 1.48 |
| **Q14Y** | | -3.99 | 0.19 | 0.53 | 0.32 | | 1.34 | 0.62 | 0.68 | | 0.62 | -0.63 |

* Shown as $\Delta\Delta G^{\text{affinity}}$ in kcal/mol

** Shown in “Monomer” column as $\Delta\Delta G^{\text{folding}}$ in kcal/mol

*** Mutants where PCR mutagenesis failed are highlighted in red

**** SppIP mutants highlighted in blue, N- and C-terminal cysteine insertions weren’t screened by DDMut-PPI or FoldX

***** HADDOCK docks shortened to “H_” with the number representing the cluster numbering used by HADDOCK

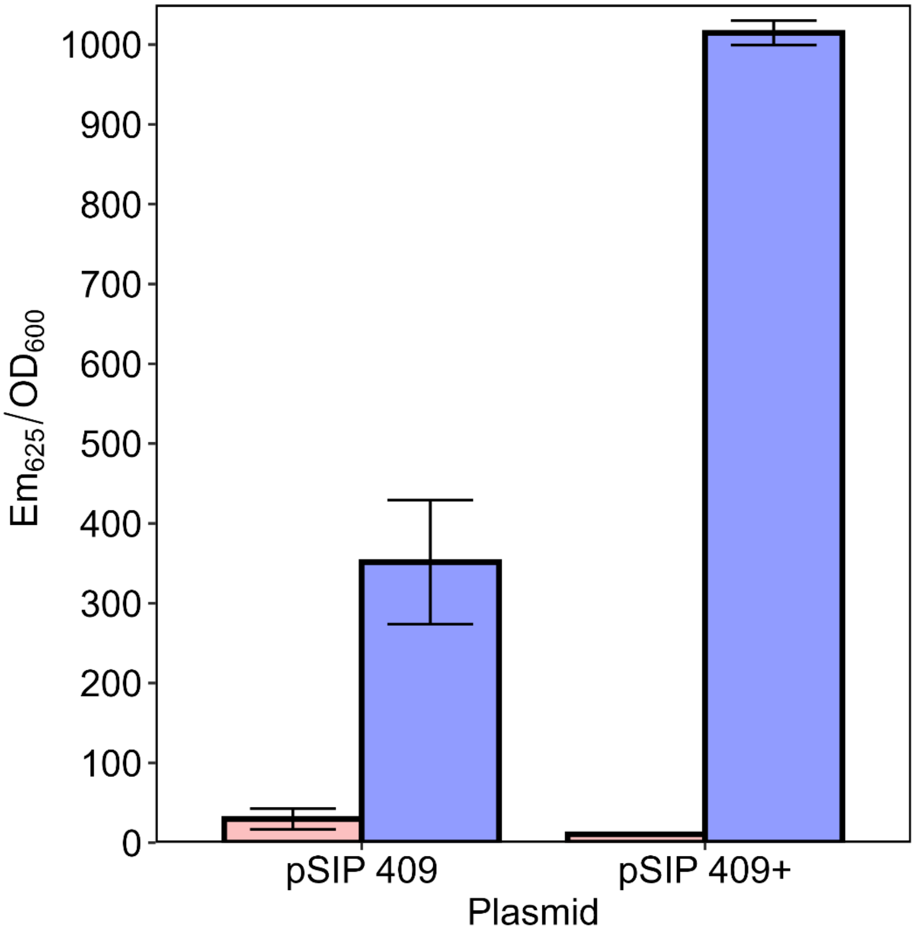


*Figure S2: Results of pSIP 409 enhancement efforts where the ribosome binding site for mCherry was changed from AGGAGA (pSIP 409) to the Shine-Dalgarno consensus sequence AGGAGG (pSIP 409+). Uninduced controls are shown as red and induced samples shown in blue, with the output reported as mean relative fluorescence ($Em_{625}/OD_{600}$) ± standard deviation ($N = 3$, $n = 3$).*

*Table S2: Single dose induction values*

| Mutation | Induction status | Replicate responses ($Em_{625}/OD_{600}$) | | | Average response ($Em_{625}/OD_{600}$) | P-value* |
|---|---|---|---|---|---|---|
| **WT** | Uninduced | 2.9 | 2.8 | 3.0 | 2.9 ± 0.1 | *N/A* |
| | Induced | 254.0 | 255.7 | 256.2 | 255.3 ± 1.1 | *N/A* |
| ***SppK variants*** | | | | | | |
| **L2P** | Uninduced | 1.1 | 1.2 | 1.2 | 1.2 ± 0.1 | 0.046 |
| | Induced | 1.1 | 1.1 | 1.0 | 1.1 ± 0.1 | $5.4 \times 10^{-5}$ |
| **Y3Q** | Uninduced | 31.0 | 32.1 | 37.0 | 33.4 ± 3.2 | $2.9 \times 10^{-3}$ |
| | Induced | 160.7 | 166.5 | 177.8 | 168.3 ± 8.7 | 0.16 |
| **Y50D** | Uninduced | 3.1 | 1.9 | 1.9 | 2.3 ± 0.7 | 0.71 |
| | Induced | 90.7 | 67.6 | 27.8 | 62.1 ± 31.8 | 0.023 |
| **Y50P** | Uninduced | 1.7 | 1.4 | 1.4 | 1.5 ± 0.2 | 0.069 |
| | Induced | 4.6 | 4.9 | 5.3 | 4.9 ± 0.3 | $4.3 \times 10^{-5}$ |
| **S54E** | Uninduced | 1.6 | 1.8 | 1.5 | 1.6 ± 0.2 | 0.090 |
| | Induced | 215.3 | 208.1 | 203.6 | 209.0 ± 5.9 | $6.7 \times 10^{-3}$ |
| **S54R** | Uninduced | 3.4 | 2.3 | 2.3 | 2.7 ± 0.7 | 0.76 |
| | Induced | 6.3 | 6.0 | 5.7 | 6.0 ± 0.3 | $4.4 \times 10^{-5}$ |
| **S116R** | Uninduced | 1.8 | 1.8 | 1.8 | 1.8 ± 0.0 | 0.14 |
| | Induced | 192.9 | 190.2 | 193.0 | 192.0 ± 1.6 | $2.4 \times 10^{-3}$ |
| **L120R** | Uninduced | 3.7 | 7.6 | 3.5 | 4.9 ± 2.3 | 0.21 |
| | Induced | 180.3 | 183.5 | 194.5 | 186.1 ± 7.4 | 0.27 |
| **L189K** | Uninduced | 3.3 | 3.1 | 2.9 | 3.1 ± 0.2 | 0.19 |
| | Induced | 143.6 | 147.9 | 143.8 | 145.1 ± 2.4 | $5.7 \times 10^{-5}$ |
| **L189N** | Uninduced | 1.7 | 1.6 | 1.6 | 1.6 ± 0.1 | 0.099 |
| | Induced | 127.6 | 127.1 | 143.5 | 132.7 ± 9.3 | 0.010 |
| **G191H** | Uninduced | 2.3 | 2.1 | 2.4 | 2.2 ± 0.2 | 0.45 |
| | Induced | 183.8 | 176.8 | 181.6 | 180.7 ± 3.6 | 0.69 |
| **G191D** | Uninduced | 2.0 | 1.7 | 1.6 | 1.8 ± 0.2 | 0.12 |
| | Induced | 144.4 | 134.0 | 126.0 | 134.8 ± 9.2 | 0.010 |
| **I200D** | Uninduced | 159.8 | 179.4 | 169.6 | 169.6 ± 9.8 | $1.1 \times 10^{-3}$ |
| | Induced | 204.8 | 202.7 | 224.8 | 210.8 ± 12.2 | 0.043 |
| ***SppIP variants*** | | | | | | |
| **N-Cys** | Induced | 51.2 | 47.1 | 46.7 | 48.4 ± 2.5 | $2.1 \times 10^{-6}$ |
| **C-Cys** | Induced | 253.1 | 243.2 | 241.6 | 246.0 ± 6.3 | 0.12 |
| **G3E** | Induced | 3.9 | 3.6 | 3.9 | 3.8 ± 0.2 | $4.3 \times 10^{-6}$ |
| **S5Y** | Induced | 264.8 | 262.7 | 250.6 | 259.4 ± 7.7 | 0.46 |
| **F8A** | Induced | 228.1 | 237.4 | 238.3 | 234.6 ± 5.7 | 0.021 |
| **I12D** | Induced | 8.5 | 8.3 | 7.8 | 8.2 ± 0.3 | $1.3 \times 10^{-6}$ |
| **Q14Y** | Induced | 266.1 | 263.6 | 265.0 | 264.9 ± 1.3 | $6.4 \times 10^{-4}$ |

* P-value calculated relative to WT induced (for induced variants) or uninduced (for uninduced variants)

*Table S3: Dose-response parameters for individual replicates*

| Mutation | Recorded min response ($Em_{625}/OD_{600}$)* | | | Recorded max response ($Em_{625}/OD_{600}$) | | | Fitted min response ($Em_{625}/OD_{600}$)** | | | Fitted max response ($Em_{625}/OD_{600}$) | | | Hill Slope | | | EC50 ($ng\mu L^{-1}$) | | | SOS Error | | |
|---|---|---|---|---|---|---|---|---|---|---|---|---|---|---|---|---|---|---|---|---|---|
| **WT** | 3.8 | 2.7 | 1.9 | 232.2 | 221.4 | 237.8 | 13.8 | 12.7 | 11.9 | 241.4 | 12.7 | 241.6 | 0.8 | 1 | 1 | 18.2 | 16.1 | 202.8 | 11.9 | 27.5 | 202.8 |
| ***SppK variants*** | | | | | | | | | | | | | | | | | | | | | |
| **L2P** | *No response* | | | | | | | | | | | | | | | | | | | | |
| **Y3Q** | 1.9 | 1.9 | 1.9 | 242.6 | 203.2 | 202.2 | 0.0 | 13.0 | 12.6 | 283.2 | 210.6 | 210 | 0.8 | 1.6 | 1.4 | 116.8 | 54.2 | 53.8 | 5.2 | 214.1 | 128.7 |
| **Y50D** | 1.7 | 1.7 | 1.7 | 34.3 | 33.5 | 29.7 | 1.8 | 1.9 | 2.1 | 34.3 | 33.6 | 29.7 | 6.3 | 6.6 | 6.5 | 359.8 | 360.4 | 360 | 0.1 | 0.4 | 1.5 |
| **Y50P** | *No response* | | | | | | | | | | | | | | | | | | | | |
| **S54E** | 3.4 | 3.4 | 3.4 | 252.8 | 263.2 | 254.1 | 18.5 | 0.0 | 51.8 | 303.1 | 323.3 | 272.6 | 0.5 | 0.4 | 0.7 | 39.3 | 38.1 | 35.7 | 35.0 | 7.2 | 0.1 |
| **S54R** | *No response* | | | | | | | | | | | | | | | | | | | | |
| **S116R** | -1.1 | -1.1 | -1.1 | 201.7 | 185.5 | 191.6 | 1.9 | 0.0 | 0.3 | 223.5 | 202.2 | 213.2 | 1.2 | 1.1 | 1.1 | 146.1 | 123.4 | 137.1 | 0.2 | 6.4 | 0.6 |
| **L120R** | 3.7 | 3.7 | 3.7 | 199.0 | 184.3 | 227.2 | 11.4 | 0.0 | 0.0 | 200.7 | 203.2 | 260.4 | 2.4 | 1.1 | 1.1 | 88.6 | 127.0 | 167.2 | 84.4 | 0.2 | 0.3 |
| **L189K** | 3.3 | 3.3 | 3.3 | 180.7 | 167.1 | 174.7 | 7.8 | 0.0 | 5.1 | $4.0 \times 10^4$ | $1.9 \times 10^3$ | $6.1 \times 10^4$ | 0.6 | 0.5 | 0.6 | $5.0 \times 10^6$ | $8.4 \times 10^4$ | $2.4 \times 10^7$ | 23.6 | 39.4 | 70.7 |
| **L189N** | 3.1 | 3.1 | 3.1 | 196.3 | 177.7 | 152.4 | 28.2 | 15.6 | 21.6 | 193.9 | 187.6 | 161.0 | 1.5 | 1.0 | 0.9 | 57.3 | 58.8 | 65.6 | 120.8 | 1.4 | 29.0 |
| **G191H** | 8.4 | 8.4 | 8.4 | 258.1 | 238.2 | 235.4 | 7.9 | 15.9 | 9.9 | 319.8 | 264.7 | 268.4 | 0.6 | 0.7 | 0.7 | 91.3 | 58.5 | 59.0 | 0.7 | 0.0 | 5.5 |
| **G191D** | 3.2 | 3.2 | 3.2 | 164.7 | 182.1 | 170.5 | 40.4 | 12.5 | 0.0 | 168.4 | 195.1 | 182.5 | 1.7 | 0.9 | 0.8 | 48 | 52.5 | 35.1 | 35.3 | 8.2 | 22.2 |
| **I200D** | 207.4 | 207.4 | 207.4 | 249.5 | 258.8 | 250.1 | 207.4 | 211.5 | 211.7 | 239.2 | 249 | 244.2 | 9.1 | 10.8 | 3.7 | 17.6 | 53.4 | 7.3 | 264.4 | 326.6 | 73.7 |
| ***SppIP variants*** | | | | | | | | | | | | | | | | | | | | | |
| **N-Cys** | 2.7 | 2.3 | 3.6 | 63.8 | 40.6 | 63.9 | 3.1 | 2.8 | 3.8 | 76.3 | 2.8 | 83 | 1.8 | 1.6 | 1.8 | 411.1 | 333.5 | 0.2 | 0.6 | 0.8 | 0.2 |
| **C-Cys** | 3.6 | 2.2 | 2.5 | 204.6 | 189.8 | 179 | 13.6 | 5.1 | 12.5 | 190.5 | 5.1 | 171.2 | 1.3 | 0.8 | 1.7 | 21.6 | 25.9 | 421.7 | 771.1 | 208 | 421.7 |
| **G3E** | *No response* | | | | | | | | | | | | | | | | | | | | |
| **S5Y** | 3 | 3.8 | 3.7 | 208.2 | 199.4 | 194.9 | 0 | 0 | 0 | 301.5 | 0 | 251.1 | 0.8 | 0.8 | 0.9 | 363.2 | 419.9 | 2.3 | 16.3 | 3.4 | 2.3 |
| **F8A** | 4.7 | 4.7 | 4.6 | 212.7 | 211.2 | 220 | 6.7 | 11.7 | 11 | 226.1 | 11.7 | 231.5 | 1 | 1.1 | 1 | 57.4 | 48.2 | 0.8 | 24.2 | 115.6 | 0.8 |
| **I12D** | *No response* | | | | | | | | | | | | | | | | | | | | |
| **Q14Y** | 4.3 | 3.5 | 3.9 | 244.2 | 248.6 | 232.4 | 14.3 | 0 | 13.9 | 246.5 | 0 | 231.6 | 0.8 | 0.6 | 1.5 | 6.1 | 5.5 | 20.8 | 216.7 | 3319.7 | 20.8 |

* Recorded values are those taken from experimental data
** Fitted values are those used for 4-parameter logistic fit

*Table S4: Time course induction results*

| Mutation | Induction status | Replicate rates $(Em_{625}/OD_{600})/hr$ | | | Average response $(Em_{625}/OD_{600})/hr$ |
|---|---|---|---|---|---|
| **WT** | Uninduced | 2.8 | 4.1 | 2.2 | 3.0 ± 1.0 |
| | Induced | 13.1 | 15.1 | 13.8 | 14.0 ± 1.0 |
| ***SppK variants*** | | | | | |
| **Y3Q** | Uninduced | 0.7 | 0.6 | 0.9 | 0.8 ± 0.1 |
| | Induced | 5.3 | 7.2 | 7.6 | 6.7 ± 1.3 |
| **Y50D** | Uninduced | 0.6 | 0.2 | 0.1 | 0.3 ± 0.2 |
| | Induced | 1.1 | 1.2 | 1.0 | 1.1 ± 0.1 |
| **S54E** | Uninduced | -0.3 | 0.0 | 0.4 | 0.0 ± 0.4 |
| | Induced | 4.6 | 7.7 | 7.4 | 6.6 ± 1.7 |
| **S116R** | Uninduced | 0.2 | 0.5 | 0.9 | 0.5 ± 0.3 |
| | Induced | 5.6 | 4.7 | 6.5 | 5.6 ± 0.9 |
| **L120R** | Uninduced | 0.0 | -0.3 | 0.0 | -0.1 ± 0.2 |
| | Induced | 6.1 | 5.8 | 8.0 | 6.6 ± 1.2 |
| **L189K** | Uninduced | 0.1 | 0.0 | 0.1 | 0.1 ± 0.1 |
| | Induced | 5.6 | 5.8 | 3.5 | 4.9 ± 1.3 |
| **L189N** | Uninduced | 1.3 | 0.9 | 1.3 | 1.2 ± 0.2 |
| | Induced | 8.9 | 8.8 | 8.3 | 8.7 ± 0.4 |
| **G191H** | Uninduced | 0.7 | 0.1 | 0.2 | 0.3 ± 0.3 |
| | Induced | 8.0 | 9.5 | 8.8 | 8.8 ± 0.8 |
| **G191D** | Uninduced | 0.7 | 0.9 | 1.1 | 0.9 ± 0.2 |
| | Induced | 6.8 | 8.3 | 7.9 | 7.6 ± 0.8 |
| **I200D** | Uninduced | 1.3 | 4.1 | 5.3 | 3.6 ± 2.0 |
| | Induced | 8.4 | 6.9 | 12.2 | 9.2 ± 2.7 |
| ***SppIP variants*** | | | | | |
| **N-Cys** | Induced | 5.9 | 8.5 | 8.0 | 7.5 ± 1.3 |
| **C-Cys** | Induced | 19.7 | 20.1 | 22.7 | 20.9 ± 1.6 |
| **S5Y** | Induced | 13.5 | 13.9 | 14.5 | 14.0 ± 0.5 |
| **F8A** | Induced | 15.2 | 14.7 | 15.3 | 15.1 ± 0.3 |
| **Q14Y** | Induced | 18.0 | 18.3 | 18.2 | 18.2 ± 0.2 |

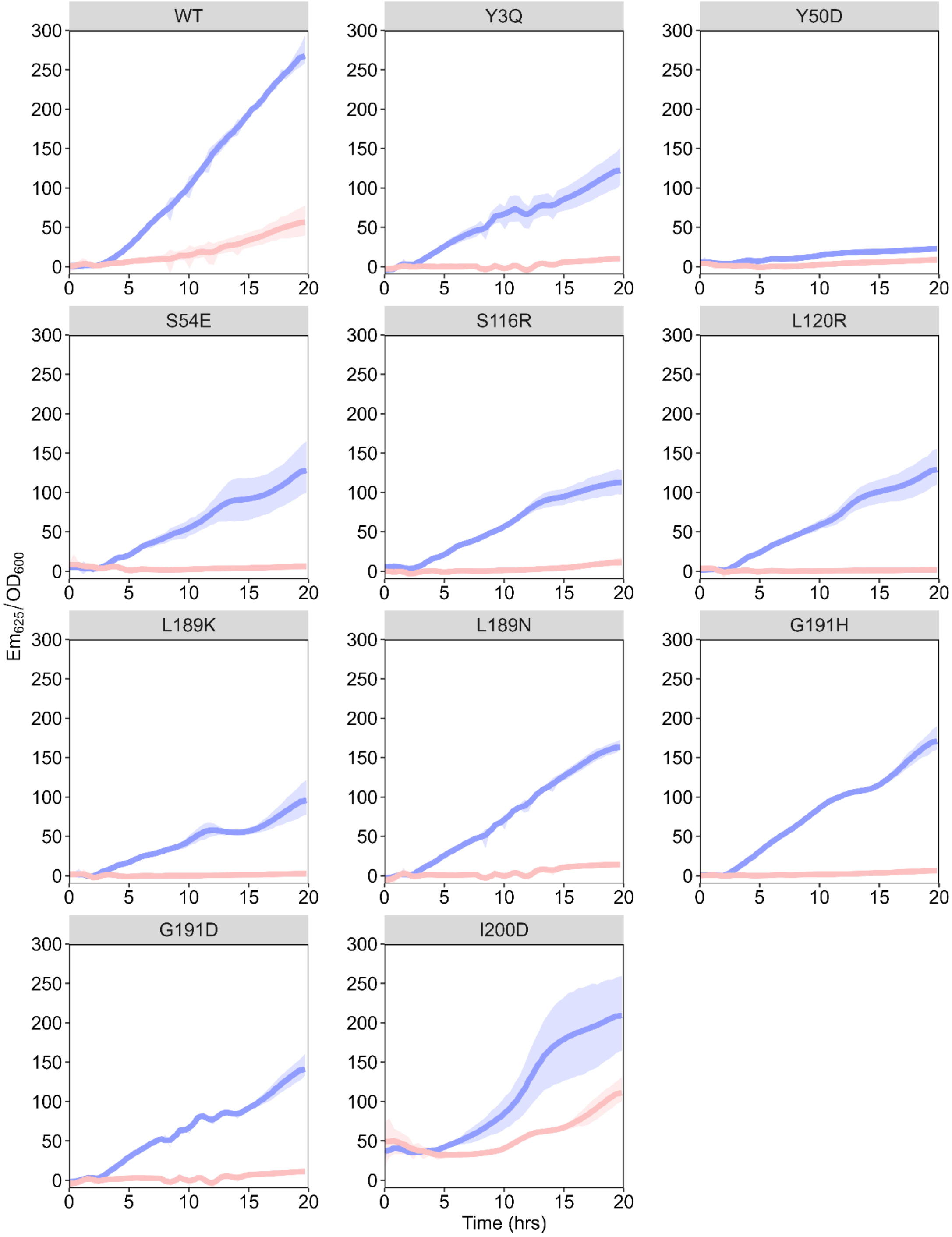


*Figure S2: Time course analysis of designed SppK mutations in the presence (blue) and absence (red) of 500ngµL$^{-1}$ SppIP, with mCherry expression reported as Em$_{625}$/OD$_{600}$ with standard deviations shown as a band along the mean value line (N = 3, n =3)*

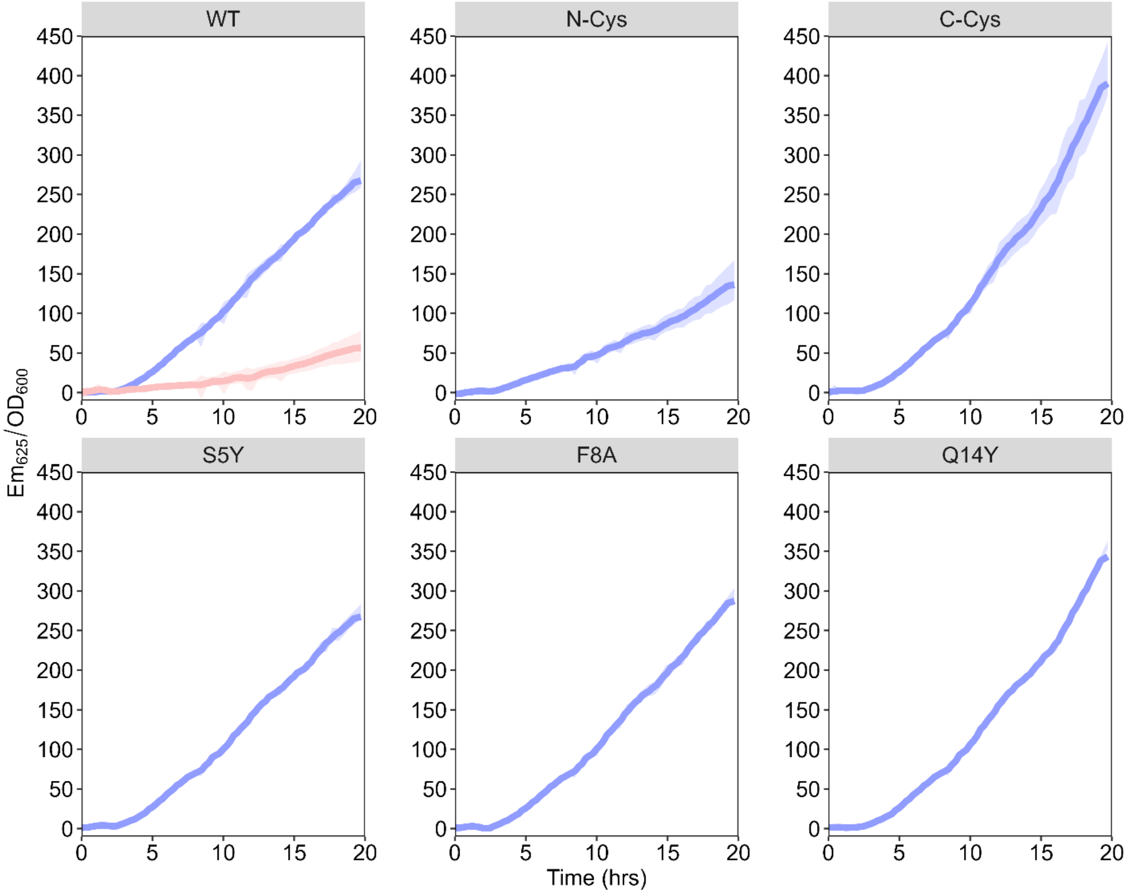


*Figure S3: Time course analysis of designed SppIP mutations in the presence (blue) and absence (red) of 500ng$\mu L^{-1}$ SppIP, with mCherry expression reported as $Em_{625}/OD_{600}$ with standard deviations shown as a band along the mean value line (N = 3, n =3)*
