## Supplementary material for "Mechanistic insights into inducer peptide recognition by the transmembrane histidine kinase of the Sakacin P system": PDB files: NOTES.txt

Protein structure folder note
- "cluster" files are those output by HADDOCK, the top ranked output structure is contained for each of the top ten clusters provided by the HADDOCK webserver
- alphafold model is the top ranked output from AlphaFold3 
- proposed_model is the theoretical model of SppK:SppIP based on collected data
